# Integrative transcriptomic profiling reveals ADAMTS2-associated collagen remodeling as a marker of myofibroblastic cancer-associated fibroblasts in aggressive prostate cancer

**DOI:** 10.64898/2026.12.22.776289

**Authors:** Jannatul Fardous, Md Niaz Morshed, Md Mahbub Hasan, Omar E. Franco

## Abstract

**Background:** ADAMTS proteases are secreted enzymes involved in extracellular matrix (ECM) remodeling. Despite their established roles in ECM remodeling, relatively little is known about the ADAMTS family in prostate cancer (PCa). In particular, their expression patterns across disease states, cellular sources, and associated biological programs remain poorly characterized.

**Methods:** We integrated bulk and single-cell transcriptomic datasets to characterize the ADAMTS family in PCa. Using TCGA-PRAD, we compared gene expression between tumor and normal tissues and assessed associations with progression-free survival and Gleason grade. Expression patterns were also compared between prostate adenocarcinoma and neuroendocrine prostate cancer (NEPC). Single-cell RNA sequencing data from prostate tumors and a pan-cancer cancer-associated fibroblast (CAF) atlas were used to identify cellular sources and CAF subtype-specific expression patterns. Co-expression, pathway enrichment, and protein network analyses were performed to characterize the biological programs associated with selected ADAMTS genes. Public ChIP-seq data, pathway enrichment, and promoter motif analyses were combined to identify potential upstream regulators.

**Results:** Five ADAMTS family members (ADAMTS2, ADAMTS6, ADAMTS7, ADAMTS13, and ADAMTS14) were associated with shorter progression-free survival, higher Gleason grade, and elevated expression in NEPC. Single-cell analyses revealed preferential expression of these genes in fibroblast-derived populations, although ADAMTS6, ADAMTS7, ADAMTS13, and ADAMTS16 were also expressed in other cell types. ADAMTS2 was preferentially enriched in myofibroblastic CAFs (myCAF), and its co-expressed genes were predominantly associated with ECM organization. ADAMTS2 expression showed consistent positive associations with collagen genes across multiple datasets, with most ADAMTS2-positive stromal cells co-expressing COL1A1, COL1A2, COL3A1, and COL4A2. In TCGA-PRAD tumors, ADAMTS2 expression showed a strong positive correlation with a collagen gene score (ρ = 0.93), and both increased with Gleason grade. TGFβ signaling emerged as the most enriched candidate upstream pathway. Integration of public ChIP-seq data and promoter motif analysis identified potential RUNX1 and SMAD binding sites within the ADAMTS2 promoter region.

**Conclusions:** ADAMTS2 represents a candidate marker of collagen-associated myCAFs in prostate cancer, with its associated stromal transcriptional program becoming more prominent in high-grade tumors. Our findings further suggest TGFβ-associated RUNX1/SMAD signaling as a potential regulator of ADAMTS2 expression, warranting experimental validation.

## Introduction

Prostate cancer is among the most frequently diagnosed malignancies in men and remains a leading cause of cancer-related mortality worldwide [1]. Although localized disease is often successfully managed, progression to metastatic castration-resistant prostate cancer (mCRPC) and treatment-emergent neuroendocrine prostate cancer (NEPC) presents substantial clinical challenges [2, 3]. While genetic and molecular alterations within malignant epithelial cells are central to disease progression, the surrounding tumor microenvironment (TME) also influences tumor growth, invasion, and therapeutic response[4, 5]. In particular, interactions between cancer cells and the stromal compartment have emerged as important contributors to aggressive prostate cancer [6].

Cancer-associated fibroblasts (CAFs) are major components of the prostate tumor stroma and actively shape the local microenvironment [7]. Through the secretion of soluble factors and remodeling of the extracellular matrix (ECM), CAFs influence tumor cell behavior and the structural properties of surrounding tissues [8]. Recent single-cell analyses of prostate tumors have demonstrated that CAFs comprise multiple transcriptionally distinct populations with specialized roles in tumor progression and stromal remodeling [9, 10]. For instrance, myofibroblastic CAFs (myCAFs) are characterized by contractile and matrix-producing programs, whereas inflammatory CAFs (iCAFs) preferentially express cytokines and chemokines [11]. This CAF heterogeneity suggests that distinct fibroblast populations may contribute differently to disease progression, highlighting the need to identify stromal markers linked to specific CAF states.

The ECM is a key component of the prostate TME that influences cell behavior through both biochemical signaling and mechanical cues [6, 12]. Collagens constitute major components of this network, and their synthesis, maturation, and organization are essential for maintaining tissue architecture [13, 14]. During prostate cancer progression, excessive collagen accumulation and changes in matrix organization can alter stromal stiffness and facilitate tumor invasion [15, 16]. These alterations depend not only on increased collagen production but also on extracellular enzymes that process and reorganize matrix components [17]. Because collagen accumulation is a defining feature of reactive prostate stroma, enzymes responsible for collagen maturation and matrix organization may provide insight into stromal programs associated with disease progression [6, 15].

The A Disintegrin and Metalloproteinase with Thrombospondin Motifs (ADAMTS) family comprises 19 secreted zinc-dependent metalloproteinases with diverse functions in extracellular matrix homeostasis [17, 18]. Despite sharing structural features, ADAMTS family members exhibit distinct substrate preferences and regulate diverse aspects of extracellular matrix biology, including proteoglycan degradation, procollagen processing, and matrix turnover [19]. Among the collagen-processing enzymes, ADAMTS2 is a well-characterized procollagen N-proteinase that removes N-terminal propeptides from fibrillar procollagens, facilitating collagen maturation and fibril assembly [20, 21]. ADAMTS3 and ADAMTS14 share related procollagen-processing functions, while other ADAMTS proteins act primarily on proteoglycans or additional extracellular substrates [22]. These functional differences raise the possibility that specific ADAMTS family members are linked to discrete stromal remodeling programs within the prostate tumor microenvironment.

Several ADAMTS family members have previously been implicated in prostate cancer (PCa), although their reported functions vary. ADAMTS1 expression has been reported to decrease in malignant prostate tissue, with reduced expression associated with metastatic disease and increased tumor vascularization [23, 24]. Experimental studies of ADAMTS15 demonstrated that its expression suppresses PCa cell proliferation and migration and reduces tumor growth in xenograft models [25]. More recently, ADAMTS2 was implicated in PCa progression through a COL1A1-associated FAK/PI3K/AKT signaling mechanism linked to ferroptosis resistance [26]. These studies indicate that ADAMTS family members contribute to prostate cancer progression through diverse mechanisms, many of which converge on extracellular matrix regulation and stromal signaling.

Despite these observations, the broader expression patterns and clinical associations of the ADAMTS family across PCa progression remain insufficiently characterized. Most previous investigations have focused on individual genes, often emphasizing their functions in malignant epithelial cells [23–26]. Because ADAMTS proteins function within the extracellular compartment, their expression in bulk tumor datasets may primarily reflect stromal cell populations, particularly fibroblasts, rather than malignant epithelial cells. The cellular distribution of progression-associated ADAMTS genes, particularly among functionally distinct CAF populations, has not been systematically defined. Furthermore, the relationship between ADAMTS expression, collagen-associated stromal transcriptional programs, and potential upstream regulatory networks remains poorly understood.

We hypothesized that specific ADAMTS family members mark CAF populations engaged in ECM remodeling during prostate cancer progression. To investigate this, we integrated bulk and single-cell transcriptomic datasets to examine ADAMTS expression, clinical associations, cellular distribution, and stromal transcriptional programs. We further explored potential transcriptional regulators using publicly available chromatin occupancy data and promoter motif analyses. Our findings identify ADAMTS2 as a prominent marker of collagen-rich myofibroblastic CAFs and implicate RUNX1/SMAD-associated transcriptional networks as potential regulators of its expression.

## Results

### Screening of ADAMTS family expression identifies genes associated with adverse clinical outcomes in prostate cancer

To evaluate the involvement of the ADAMTS family in prostate cancer, we first examined their expression patterns in tumor and normal prostate tissues using the TCGA-PRAD cohort. Several ADAMTS genes, including *ADAMTS1*, *ADAMTS5*, *ADAMTS8*, *ADAMTS9*, *ADAMTS10*, *ADAMTS15*, *ADAMTS18*, and *ADAMTS19*, showed significantly reduced expression in prostate tumors (Supplementary Figure S1). In contrast, *ADAMTS2*, *ADAMTS3*, *ADAMTS13*, and *ADAMTS16* were significantly upregulated in tumors compared with normal prostate tissues (Figure 1A-B). We next evaluated the clinical relevance of ADAMTS expression using Kaplan-Meier progression-free survival analysis. Higher expression of *ADAMTS2*, *ADAMTS6*, *ADAMTS7*, *ADAMTS10*, *ADAMTS12*, and *ADAMTS13*, as well as *ADAMTS14*, was significantly associated with poorer progression-free survival, whereas *ADAMTS16* showed nonsignificant trends toward unfavorable outcomes (Figure 1C; Supplementary Figure S2). Conversely, higher expression of several other ADAMTS family members was associated with more favorable outcomes (Supplementary Figure S2B), indicating distinct prognostic associations among members of this family. Among the genes associated with unfavorable survival outcomes, *ADAMTS2* and *ADAMTS13* were also significantly overexpressed in prostate tumors. Although *ADAMTS6* and *ADAMTS7* did not differ significantly between tumor and normal tissues, their associations with poorer progression-free survival suggested potential clinical relevance.

**Figure 1.**
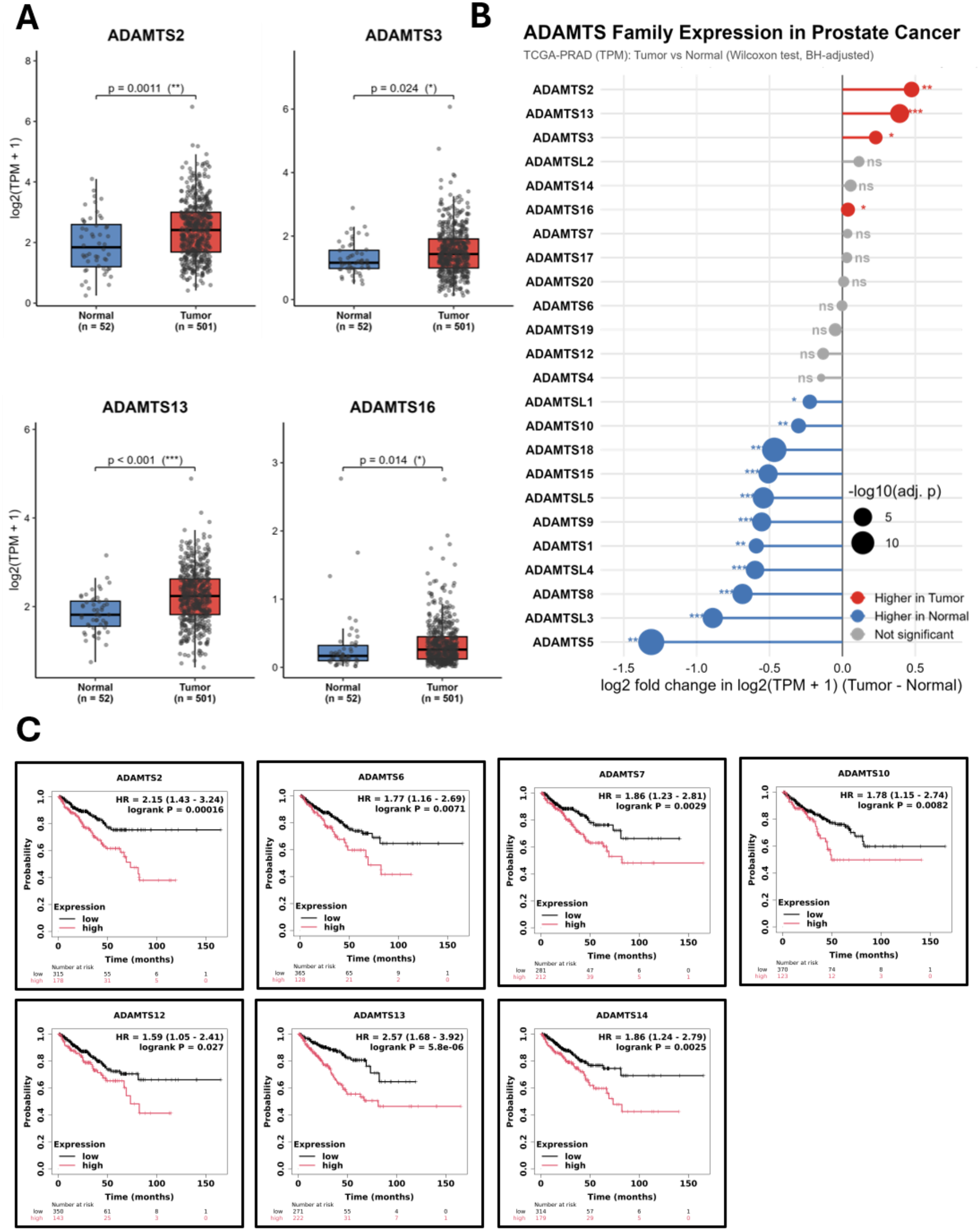
Differential expression of ADAMTS family members in prostate cancer and their association with progression-free survival. (A) Expression of ADAMTS2, ADAMTS3, ADAMTS13, and ADAMTS16 in normal prostate tissues and prostate tumors from the TCGA-PRAD cohort. Expression is presented as log₂(TPM + 1). (B) Differential expression of ADAMTS family members between prostate tumors and normal tissues. (C) Kaplan-Meier analysis of progression-free survival stratified by high (red) and low (black) expression of ADAMTS2, ADAMTS6, ADAMTS7, ADAMTS10, ADAMTS12, ADAMTS13, and ADAMTS14.

Overall, these findings reveal distinct expression patterns and prognostic associations among ADAMTS family members in prostate cancer, identifying several genes associated with unfavorable clinical outcomes.

### Expression of selected ADAMTS family members is associated with higher gleason scores and neuroendocrine prostate cancer

To determine whether ADAMTS genes associated with unfavorable clinical outcomes were also linked to disease aggressiveness, we examined their expression across non-malignant prostate tissues, prostate adenocarcinoma, and NEPC. We further assessed their relationship with histological grade by comparing expression across tumors stratified into Gleason score (GS) 6, 7, 8, and 9-10 groups. Analysis across disease states revealed substantial variation in ADAMTS expression (Figure 2A; Supplementary Figure S3A). *ADAMTS2*, *ADAMTS4*, *ADAMTS6*, *ADAMTS7*, *ADAMTS10, ADAMTS12, ADAMTS13*, *ADAMTS14*, *ADAMTS16*, and *ADAMTS20* were significantly more highly expressed in NEPC than in non-malignant prostate tissues and prostate adenocarcinoma. Among these genes, particularly pronounced differences were observed for *ADAMTS2*, *ADAMTS6*, *ADAMTS7*, *ADAMTS13*, and *ADAMTS14*. Analysis of tumors stratified by Gleason score revealed significant increasing expression trends for *ADAMTS2*, *ADAMTS6*, *ADAMTS7*, *ADAMTS13*, *ADAMTS14*, *ADAMTS16*, and *ADAMTS20* (Figure 2B). The most prominent grade-associated increases were observed for *ADAMTS2*, *ADAMTS13*, *ADAMTS14*, and *ADAMTS16*, with the highest expression generally detected in GS9-10 tumors. In contrast, several other ADAMTS family members exhibited decreasing expression trends across Gleason scores (Supplementary Figure S3B), further demonstrating the heterogeneity of ADAMTS expression in prostate cancer.

**Figure 2.**
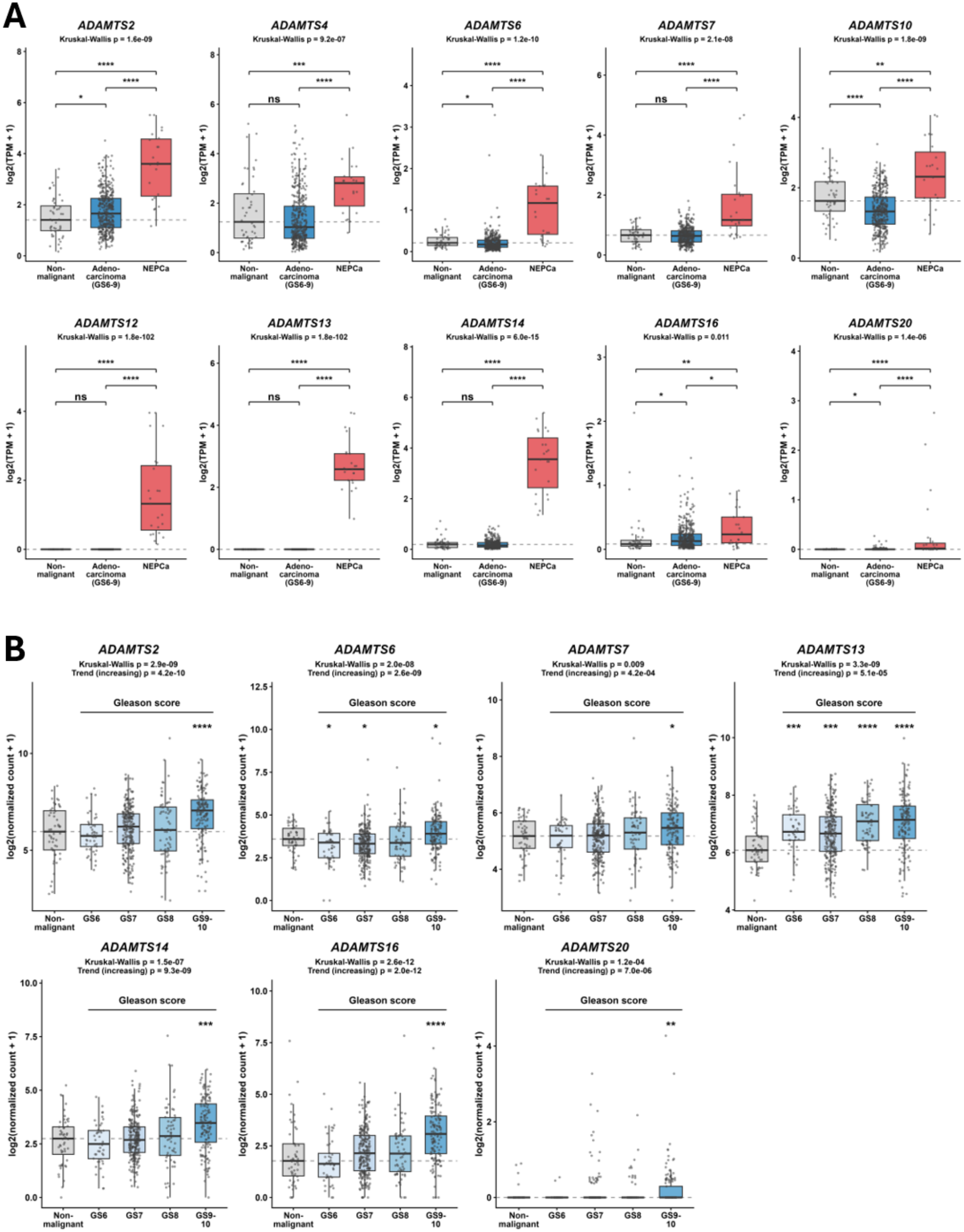
Several ADAMTS genes are associated with higher Gleason scores and neuroendocrine prostate cancer. (A) Expression of selected ADAMTS genes across non-malignant prostate tissues, prostate adenocarcinoma (GS6-9), and neuroendocrine prostate cancer. (B) Expression of selected ADAMTS genes in non-malignant prostate tissues and tumors stratified by Gleason score (GS6, GS7, GS8, and GS9-10). Overall group differences were assessed using the Kruskal-Wallis test and increasing expression trends across Gleason scores were evaluated in (B). Statistical significance: ns, not significant; *p < 0.05, **p < 0.01, ***p < 0.001, ****p < 0.0001.

Among the genes examined, *ADAMTS2*, *ADAMTS6*, *ADAMTS7*, *ADAMTS13*, and *ADAMTS14* were consistently associated with poorer progression-free survival, higher Gleason scores, and elevated expression in NEPC. Although its survival association did not reach statistical significance, *ADAMTS16* was significantly overexpressed in prostate tumors and exhibited positive associations with Gleason score and NEPC. We therefore prioritized these six genes for further investigation, focusing on their cellular distribution within the prostate TME.

### Progression-associated ADAMTS genes exhibit distinct expression patterns across cancer-associated fibroblast subpopulations

To identify the cellular populations contributing to ADAMTS expression in prostate tumors, we first examined publicly available transcriptomic data from PCa cell lines. Expression of selected ADAMTS genes varied across androgen receptor-positive (AR⁺) adenocarcinoma, androgen receptor-negative (AR⁻) adenocarcinoma, and NEPC cell lines, without a consistent expression pattern across the genes examined (Supplementary Figure S4). We therefore investigated their cellular distribution within prostate tumors using scRNA-seq. Single-cell analysis revealed heterogeneous expression of ADAMTS family members across epithelial, malignant, stromal, and immune cell populations (Supplementary Figure S5). Several candidate ADAMTS genes were enriched within stromal fibroblast populations, although their cellular specificity varied (Figure 3A). *ADAMTS2* and *ADAMTS14* showed prominent expression in fibroblasts and myofibroblasts, whereas *ADAMTS6*, *ADAMTS7*, *ADAMTS13*, and *ADAMTS16* exhibited broader cellular distributions that included epithelial, endothelial, and malignant cell populations. Similar expression patterns were observed in an independent prostate cancer scRNA-seq dataset (Supplementary Figure S6A). To further characterize their stromal distribution, we examined ADAMTS expression across fibroblast and cancer-associated fibroblast (CAF) subpopulations in both datasets (Figure 3B-C). *ADAMTS2* showed particularly strong enrichment within fibroblast and myofibroblastic CAF (myCAF) populations, while *ADAMTS6*, *ADAMTS7*, *ADAMTS13*, and *ADAMTS14* were also expressed within distinct CAF subpopulations. These findings identified fibroblasts as an important cellular source of several progression-associated ADAMTS genes.

**Figure 3.**
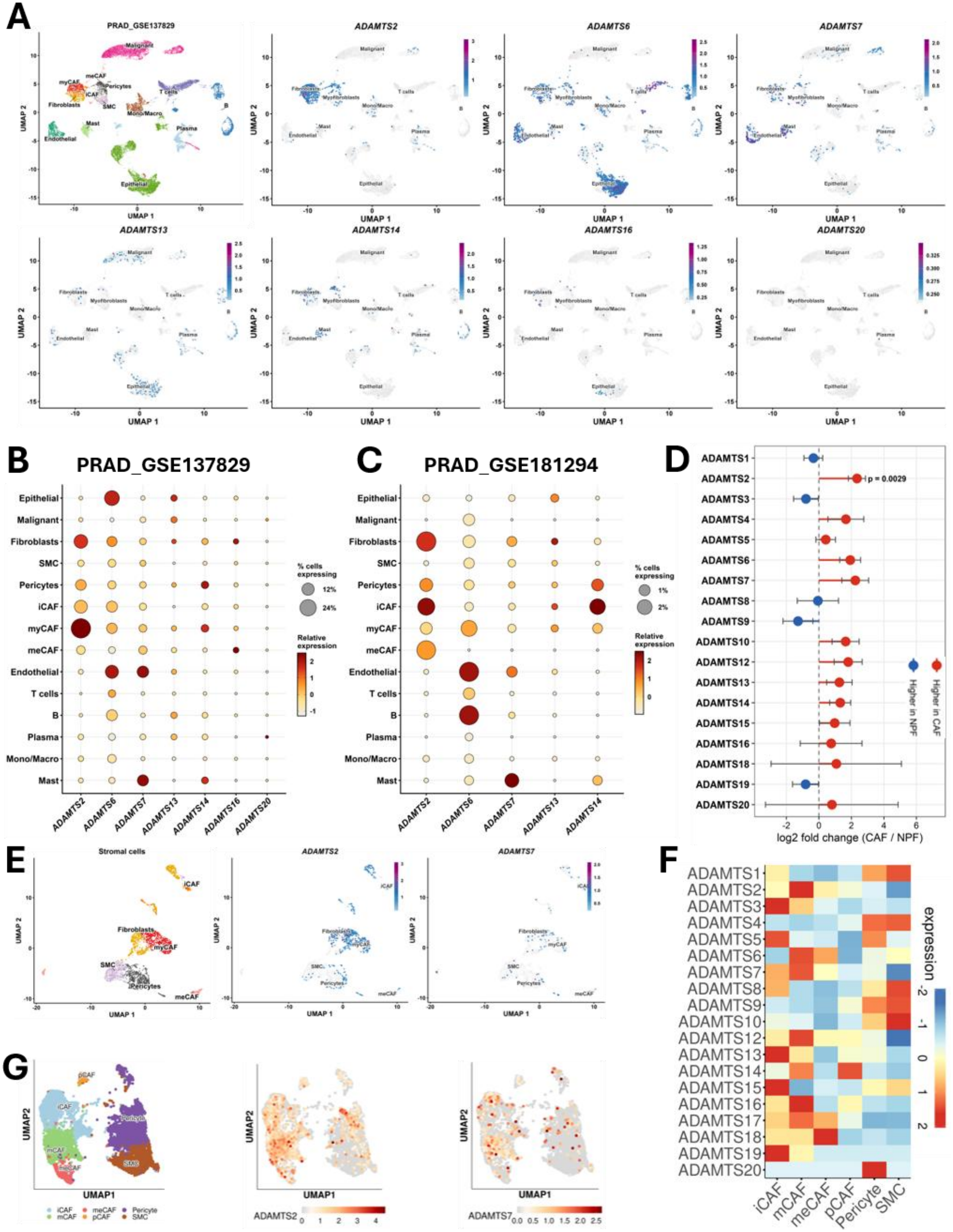
Progression-associated ADAMTS genes exhibit distinct expression patterns across prostate cancer-associated fibroblast subpopulations. (A) UMAP plots showing annotated cell populations and the expression of ADAMTS genes in the prostate tumor scRNA-seq dataset GSE137829. (B-C) Dot plots showing ADAMTS expression across cell populations in GSE137829 (B) and GSE181294 (C). (D) Log₂ fold changes in ADAMTS expression between cancer-associated fibroblasts (CAFs) and normal prostate fibroblasts (NPFs). (E) UMAP plots showing annotated stromal populations and the expression of ADAMTS2 and ADAMTS7 in GSE137829. (F) Heatmap showing scaled ADAMTS expression across stromal subpopulations in a pan-cancer CAF atlas. (G) UMAP plots showing CAF subtype annotations and the distribution of ADAMTS2 and ADAMTS7 expression in the pan-cancer CAF atlas. iCAF, inflammatory CAF; myCAF, myofibroblastic CAF; meCAF, metabolic CAF; pCAF, proliferative CAF; SMC, smooth muscle cell.

We next examined whether these expression patterns were consistent with differences between cancer-associated fibroblasts and normal prostate fibroblasts (NPFs). Analysis of bulk transcriptomic data revealed higher expression of *ADAMTS2*, *ADAMTS6*, *ADAMTS7*, and *ADAMTS13* in CAFs relative to NPFs (Figure 3D; Supplementary Figure S6B). Further comparison of normalized read counts following sample exclusion showed significantly higher expression of *ADAMTS2* and *ADAMTS7* in CAFs, whereas *ADAMTS6* and *ADAMTS13* exhibited nonsignificant increases (Supplementary Figure S6C). Stromal cell-specific UMAP visualization further demonstrated the distribution of *ADAMTS2* and *ADAMTS7* across CAF populations (Figure 3E).

Given the heterogeneity of ADAMTS expression among fibroblast populations, we next examined their distribution using a pan-cancer single-cell CAF atlas comprising breast, colorectal, liver, ovarian, prostate, and endometrial tumors. The analysis included inflammatory CAFs (iCAFs), myCAFs, metabolic CAFs (meCAFs), proliferative CAFs (pCAFs), pericytes, and smooth muscle cells (Figure 3F). Within these stromal populations, *ADAMTS2* showed prominent enrichment in myCAFs, whereas *ADAMTS7* exhibited relatively greater enrichment in iCAFs (Figure 3G). These findings indicate that several progression-associated ADAMTS genes are enriched in fibroblast populations within prostate tumors. In particular, the distinct distribution of *ADAMTS2* and *ADAMTS7* across CAF subtypes suggests that these genes are associated with different stromal transcriptional states.

### ADAMTS2 and ADAMTS7 expression is associated with extracellular matrix organization in prostate stromal cells

Having identified *ADAMTS2* and *ADAMTS7* as CAF-enriched genes, we next investigated the biological processes associated with their expression. Co-expression analysis was performed using pan-cancer CAF transcriptomic data from the scCAF atlas, followed by Gene Ontology (GO) enrichment analysis of genes positively correlated with each candidate. Genes co-expressed with *ADAMTS2* were significantly enriched in biological processes related to extracellular matrix (ECM) organization, collagen fibril organization, extracellular structure organization, and regulation of ECM organization (Figure 4A). Analysis of *ADAMTS7*-associated genes similarly identified enrichment of ECM organization, extracellular structure organization, and collagen fibril organization (Figure 4B). To examine the overlap between these transcriptional programs, we compared genes contributing to the enriched ECM organization pathways in the *ADAMTS2* and *ADAMTS7* co-expression networks. Seven shared genes were identified: *COL12A1*, *COL18A1*, *MMP14*, *MMP2*, *PXDN*, *COL4A1*, and *COL4A2* (Figure 4C). These genes encode collagen family members and enzymes involved in ECM organization and remodeling, supporting the association of both ADAMTS genes with matrix-related biological processes.

**Figure 4.**
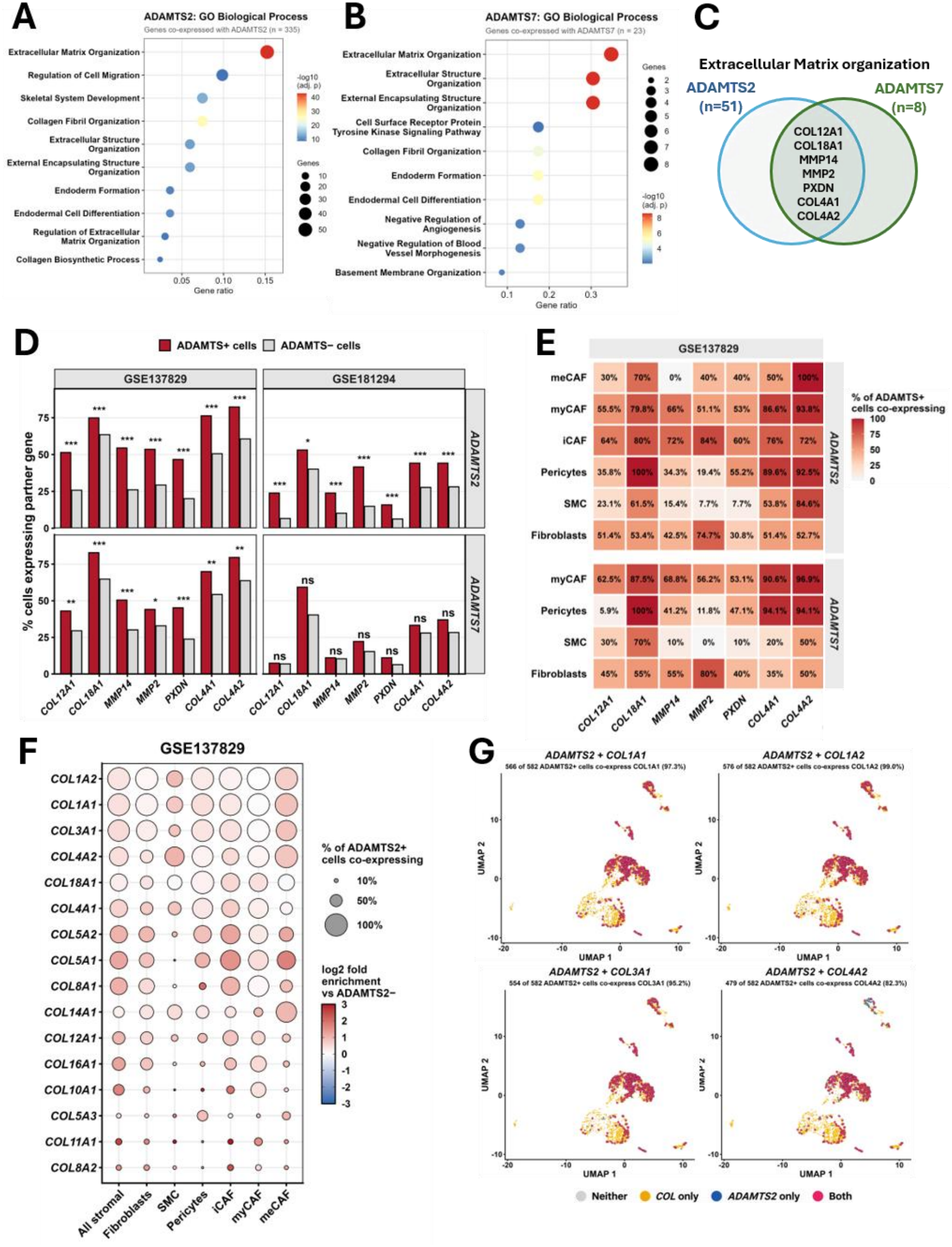
ADAMTS2 and ADAMTS7 expression is associated with extracellular matrix organization in prostate cancer stromal cells. (A-B) Gene Ontology Biological Process enrichment analysis of genes positively co-expressed with ADAMTS2 (A) and ADAMTS7 (B). (C) Venn diagram showing shared ECM organization-associated genes between ADAMTS2 and ADAMTS7 co-expression networks. (D) Comparison of shared ECM-associated gene expression frequencies between ADAMTS-positive and ADAMTS-negative stromal cells in GSE137829 and GSE181294. (E) Heatmaps showing the percentage of ADAMTS-positive cells co-expressing shared ECM-associated genes across stromal subpopulations in GSE137829. (F) Collagen gene co-expression across stromal populations. Dot size represents the percentage of ADAMTS2-positive cells co-expressing each collagen gene, and color indicates log₂ fold enrichment relative to ADAMTS2-negative cells. (G) UMAP plots showing the co-expression of ADAMTS2 with COL1A1, COL1A2, COL3A1, and COL4A2 in GSE137829 stromal cells.

We next examined whether these ECM-associated genes were preferentially expressed in ADAMTS-positive stromal cells. Analysis of two independent prostate cancer scRNA-seq datasets revealed higher expression frequencies of several ECM-associated genes in *ADAMTS2*-positive stromal cells compared with their negative counterparts (Figure 4D). Similar associations were observed for *ADAMTS7* in GSE137829, although these were not consistently reproduced in GSE181294. Examination of individual stromal subpopulations revealed prominent co-expression of collagen genes and matrix-remodeling enzymes in *ADAMTS2*-positive myCAFs, while *ADAMTS7*-positive stromal populations also expressed several of the shared ECM-associated genes (Figure 4E). Protein-protein interaction network analysis revealed extensive functional connectivity among ADAMTS2, ADAMTS7, and the shared ECM-associated proteins, including collagen family members and matrix-remodeling enzymes (Supplementary Figure S7A). Given the more consistent association of *ADAMTS2* with ECM-associated gene expression across both single-cell datasets, we focused subsequent analyses on *ADAMTS2*.

To characterize the *ADAMTS2*-associated ECM program more comprehensively, we examined all 51 genes contributing to the enriched ECM organization pathway. Many of these genes were more frequently expressed in *ADAMTS2*-positive stromal cells, with collagen family members showing particularly prominent associations (Supplementary Figure S7B-C). These observations, together with the enrichment of collagen-related biological processes identified through GO analysis (Figure 4A), prompted further investigation of collagen gene expression. Collagen genes were broadly enriched in *ADAMTS2*-positive stromal cells, particularly within fibroblast-derived populations (Figure 4F). UMAP visualization demonstrated substantial overlap between *ADAMTS2* expression and representative collagen genes, including *COL1A1*, *COL1A2*, *COL3A1*, and *COL4A2* (Figure 4G). Among *ADAMTS2*-positive stromal cells, 97.3%, 99.0%, 95.2%, and 82.3% co-expressed *COL1A1*, *COL1A2*, *COL3A1*, and *COL4A2*, respectively. These findings identify *ADAMTS2* expression as a feature of fibroblast populations characterized by a collagen-associated transcriptional program and suggest a close relationship between *ADAMTS2* and the ECM-producing stromal compartment of prostate tumors.

### ADAMTS2 expression correlates with a collagen-rich transcriptional program in patients

To determine whether the association between *ADAMTS2* and collagen-related gene expression extended beyond individual stromal cells, we examined their relationship in bulk prostate tumor transcriptomic data from the TCGA-PRAD cohort. Spearman correlation analysis revealed significant positive associations between *ADAMTS2* and all 16 collagen genes examined (Figure 5A). The strongest correlations were observed for *COL1A1* (ρ = 0.93), *COL3A1* (ρ = 0.91), *COL1A2* (ρ = 0.90), and *COL8A1* (ρ = 0.90). Strong positive correlations were also observed for *COL5A2*, *COL5A1*, *COL10A1*, *COL4A1*, and *COL4A2*. Pairwise scatterplots illustrated these relationships across individual prostate tumor samples (Figure 5B).

**Figure 5.**
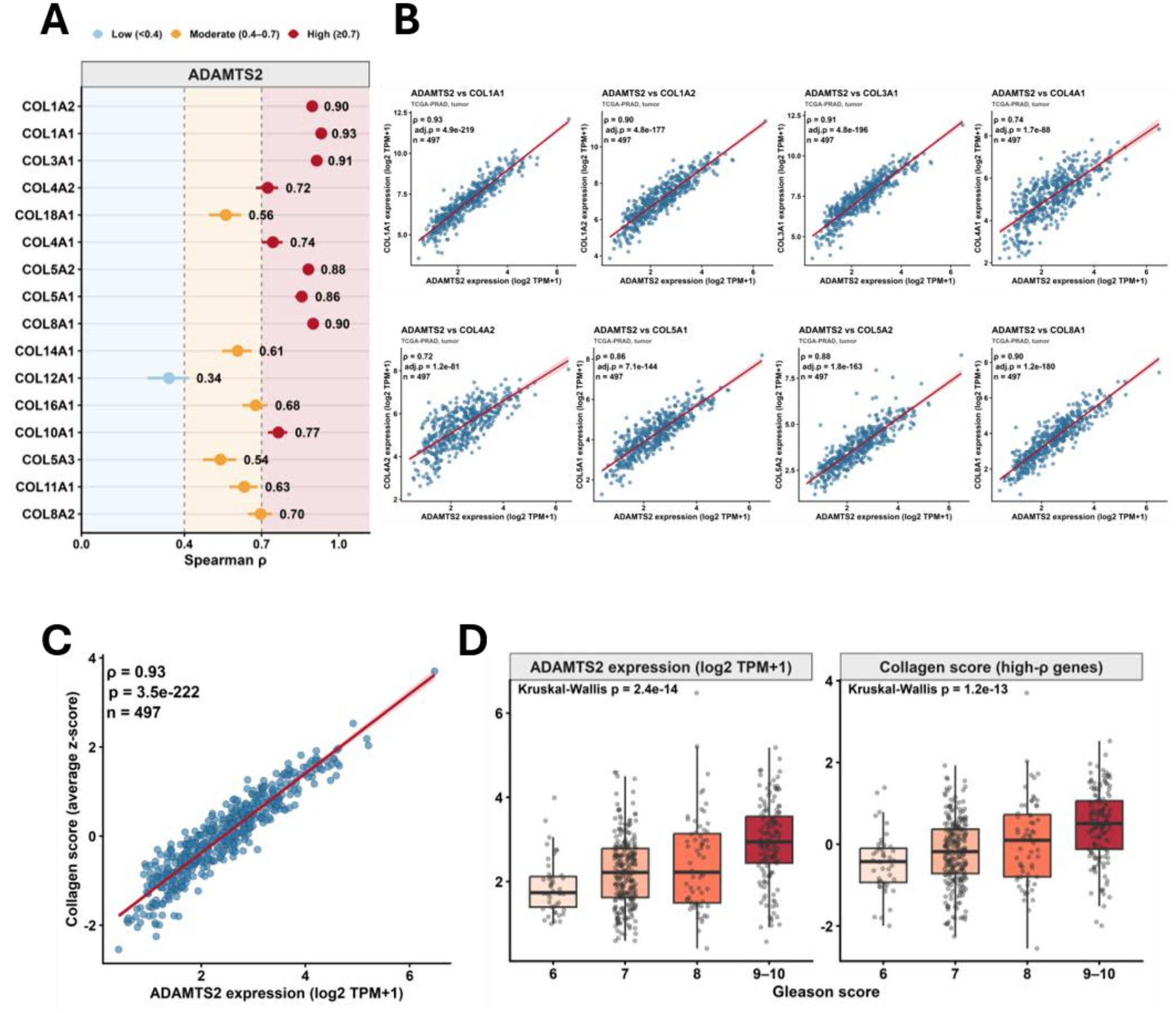
ADAMTS2 expression correlates with a collagen-rich transcriptional program and higher Gleason scores. (A) Spearman correlations between ADAMTS2 and 16 collagen genes in the TCGA-PRAD cohort. Dots represent correlation coefficients (ρ), and whiskers indicate 95% confidence intervals. All correlations were significant after Benjamini-Hochberg adjustment (adjusted p < 0.001). (B) Scatterplots showing correlations between ADAMTS2 and eight representative collagen genes in prostate tumors (n = 497). (C) Correlation between ADAMTS2 expression and a composite collagen score calculated as the average standardized expression (z-score) of collagen genes selected for their strong correlation with ADAMTS2. (D) Distribution of ADAMTS2 expression and collagen scores across Gleason score groups (GS6, GS7, GS8, and GS9-10). Group differences were assessed using the Kruskal-Wallis test. Each dot represents an individual tumor sample.

To summarize the relationship between *ADAMTS2* expression and collagen-associated transcription, we generated a composite collagen score based on the average standardized expression of collagen genes selected for their strong correlation with *ADAMTS2*. Expression of *ADAMTS2* was strongly correlated with this score (ρ = 0.93, *p* = 3.5 × 10⁻²²²; Figure 5C), indicating that tumors with higher *ADAMTS2* expression exhibit a coordinated collagen-associated transcriptional program. Given the positive association between *ADAMTS2* expression and Gleason score (Figure 2B), we next examined whether the collagen score showed a similar relationship with histological grade. Both *ADAMTS2* expression and the collagen score differed significantly across Gleason score groups (*p* = 2.4 × 10⁻¹⁴ and *p* = 1.2 × 10⁻¹³, respectively), with the highest levels observed in GS9-10 tumors (Figure 5D). These results demonstrate a strong transcriptional association between *ADAMTS2* and collagen-related genes in prostate tumors. Together with the single-cell findings, they suggest that *ADAMTS2* may serve as a marker of collagen-rich stromal transcriptional states associated with higher-grade prostate cancer.

### Integrated transcriptomic and regulatory analyses identify RUNX1 and SMADs as candidate regulators of ADAMTS2 expression

Given the association of *ADAMTS2* with collagen-rich fibroblast populations, we next investigated potential transcriptional mechanisms underlying its expression. We integrated publicly available chromatin immunoprecipitation sequencing (ChIP-seq) datasets, stromal single-cell transcriptomic data, upstream signaling pathway enrichment analysis, and transcription factor binding motif predictions to identify candidate upstream regulators. Analysis of publicly available ChIP-seq datasets identified several regulatory proteins with evidence of occupancy near the *ADAMTS2* transcription start site (TSS), including RNF2, SUZ12, SPI1, MYC, RUNX1, SMARCA4, AR, MAX, ESR1, KMT2A, and JARID2 (Figure 6A). To assess their potential relevance within the prostate tumor stroma, we examined the expression of these candidates and additional regulatory factors in stromal scRNA-seq data. *RUNX1*, *RNF2*, *RUNX1T1*, *SMARCA4*, *KDM2B*, *MEAF6*, *MAX*, *ESR1*, *MAZ*, *KMT2A*, and *MYC* were more frequently expressed in *ADAMTS2*-positive stromal cells than in *ADAMTS2*-negative cells (Figure 6B; Supplementary Figure S8B). Conversely, stromal cells expressing these factors showed higher frequencies of *ADAMTS2* expression, indicating associations between *ADAMTS2* and several transcriptional regulators.

**Figure 6.**
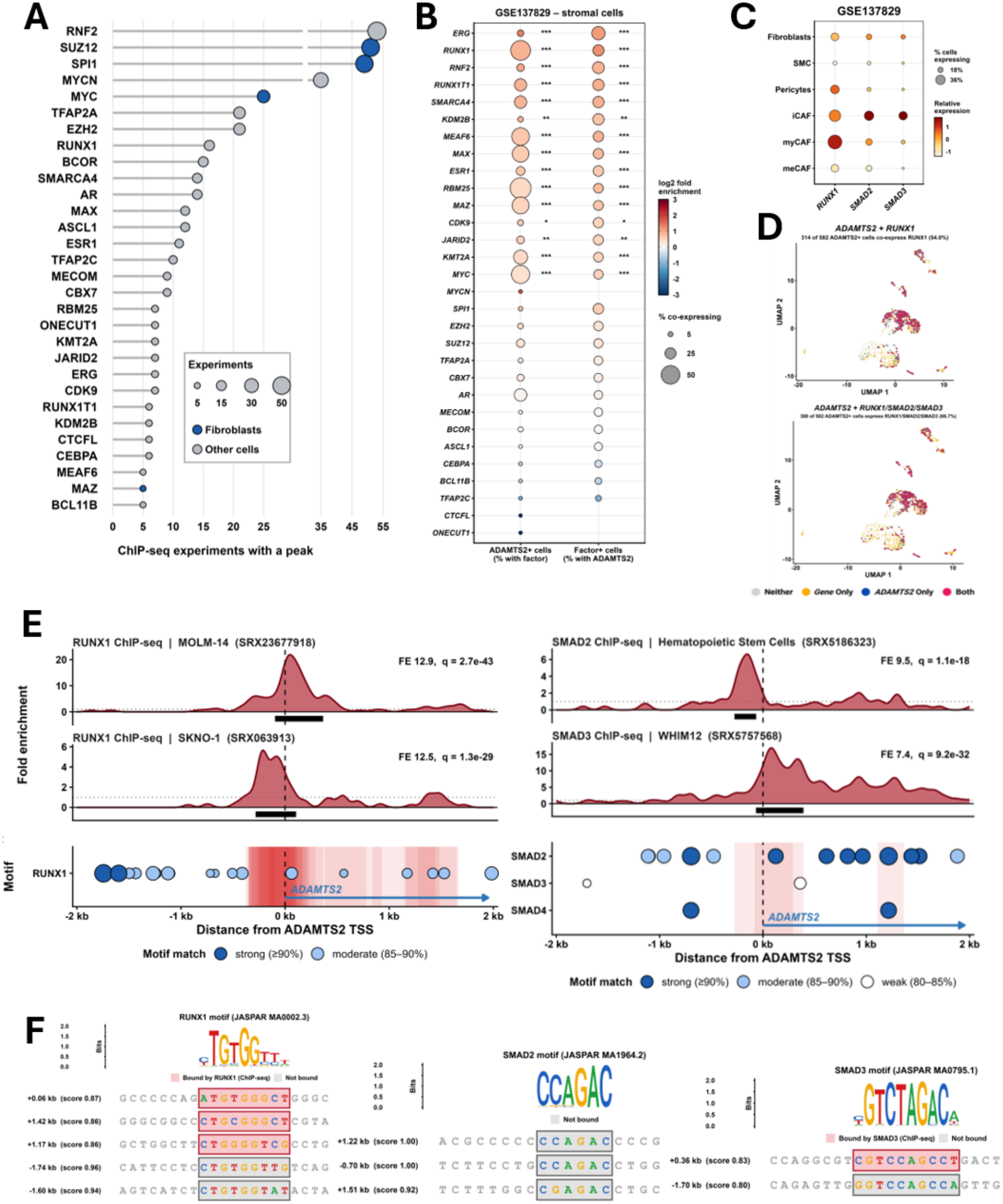
Integrated transcriptomic and regulatory analyses identify RUNX1 and SMADs as potential transcriptional regulators of ADAMTS2. (A) Candidate regulatory factors ranked by the number of publicly available ChIP-seq experiments showing occupancy near the ADAMTS2 transcription start site (TSS). Blue indicates factors with binding evidence in fibroblasts. (B) Bidirectional co-expression analysis of ADAMTS2 and candidate regulatory factors in stromal cells from GSE137829. (C) Expression of RUNX1, SMAD2, and SMAD3 across stromal subpopulations. (D) UMAP plots showing the co-expression of ADAMTS2 with RUNX1 and the combined RUNX1/SMAD2/SMAD3 expression module. (E) Representative RUNX1, SMAD2, and SMAD3 ChIP-seq enrichment profiles from publicly available datasets and predicted RUNX1, SMAD2, SMAD3, and SMAD4 binding motifs within ±2 kb of the ADAMTS2 TSS. (F) JASPAR-derived sequence logos and representative predicted binding sites for RUNX1, SMAD2, and SMAD3 within the ADAMTS2 regulatory region. Highlighted sequences distinguish predicted motifs overlapping ChIP-seq-supported regions from those without binding evidence.

To gain insight into signaling pathways potentially associated with *ADAMTS2* expression, we performed upstream pathway enrichment analysis using *ADAMTS2* co-expressed genes. TGF-β signaling showed the strongest enrichment among the pathways examined, followed by hypoxia-associated signaling (Supplementary Figure S8A). Given the established role of TGF-β signaling in fibroblast activation and ECM remodeling, these findings suggested that *ADAMTS2* expression may be associated with a TGF-β-responsive transcriptional program. Among the candidate transcription factors identified, RUNX1 was of particular interest because of its potential involvement in SMAD-dependent transcriptional regulation. We therefore examined the distribution of *RUNX1*, *SMAD2*, and *SMAD3* across stromal subpopulations. *RUNX1* showed prominent expression in myCAFs, the same CAF subtype in which *ADAMTS2* was enriched, whereas *SMAD2* and *SMAD3* exhibited relatively higher expression in iCAFs (Figure 6C).

Single-cell co-expression analysis revealed substantial overlap between *ADAMTS2* and *RUNX1* expression within stromal populations (Figure 6D). Further analysis of the combined *RUNX1/SMAD2/SMAD3* expression module showed that 66.7% of *ADAMTS2*-positive stromal cells were module-positive, compared with 42.2% of *ADAMTS2*-negative cells. Conversely, *ADAMTS2* expression was detected in 23.1% of module-positive cells compared with 9.9% of module-negative cells (Supplementary Figure S8C). UMAP visualization further demonstrated overlapping expression of *ADAMTS2* with *SMAD2* and *SMAD3* within stromal populations (Supplementary Figure S8D).

We next examined whether RUNX1 and SMAD transcription factors showed evidence of occupancy at regulatory regions of the *ADAMTS2* locus. Analysis of publicly available ChIP-seq profiles identified RUNX1, SMAD2, and SMAD3 enrichment near the *ADAMTS2* TSS in their respective source cell types (Figure 6E). Motif analysis using JASPAR identified multiple predicted RUNX1- and SMAD-binding sites within ±2 kb of the *ADAMTS2* TSS. Several predicted RUNX1- and SMAD3-binding sequences overlapped regions supported by ChIP-seq enrichment (Figure 6F), providing additional evidence for their potential involvement in *ADAMTS2* transcriptional regulation. Collectively, these analyses identify RUNX1 and SMAD transcription factors as candidate regulators of *ADAMTS2* expression in prostate cancer-associated fibroblasts.

Their associations with *ADAMTS2*-positive stromal cells, expression within CAF subpopulations, and evidence of occupancy near the *ADAMTS2* locus suggest a potential link between TGF-β-associated transcriptional signaling and *ADAMTS2* expression in collagen-rich fibroblast populations. Direct experimental validation is required to establish whether RUNX1 and SMAD factors regulate *ADAMTS2* transcription in prostate CAFs.

## Discussion

Extracellular matrix remodeling is a hallmark of the prostate tumor microenvironment, and ADAMTS proteases contribute to this process through their diverse functions in matrix processing and homeostasis [6, 17]. Despite their established biological functions, relatively little is known about the ADAMTS family in prostate cancer. In this study, we examined ADAMTS expression across prostate cancer cohorts and identified several family members associated with adverse clinical features. Single-cell analyses revealed distinct cellular expression patterns, with ADAMTS2 preferentially enriched in myCAFs. ADAMTS2 expression was strongly associated with collagen-related transcriptional programs, particularly in high-grade tumors. Our regulatory analyses further identified TGFβ-associated RUNX1/SMAD signaling as a potential upstream regulator of ADAMTS2 expression.

Our family-wide analysis revealed distinct expression patterns and clinical associations among ADAMTS members. ADAMTS2, ADAMTS3, ADAMTS13, and ADAMTS16 were elevated in prostate tumors, whereas several other members showed reduced expression. Higher expression of ADAMTS2, ADAMTS6, ADAMTS7, ADAMTS13, ADAMTS14, and ADAMTS16 was associated with shorter progression-free survival and higher Gleason grade, and these genes were more highly expressed in NEPC. Previous studies have reported different roles for individual ADAMTS proteins in prostate cancer. Gustavsson and colleagues reported reduced ADAMTS1 expression in PCa, with lower protein levels associated with metastatic disease and increased tumor vascularization in hormone-refractory tumors [23]. Experimental expression of ADAMTS15 suppressed prostate cancer cell proliferation and migration and reduced xenograft growth [25]. In contrast, Ning and colleagues recently implicated ADAMTS2 in prostate cancer growth and invasion through COL1A1-associated FAK/PI3K/AKT signaling and suppression of ferroptosis [26]. While their study focused on ADAMTS2 in cancer cells, our single-cell data point to fibroblasts as its predominant cellular source in patient tumors. Another observation from our analysis was that differences between tumor and normal tissue expression did not consistently predict survival associations. The clinical relevance of individual ADAMTS members may therefore depend on their cellular origin and the biological context in which they are expressed.

The cellular distribution of progression-associated ADAMTS genes offers a possible explanation for these differences. Expression patterns in prostate cancer cell lines did not consistently reproduce those observed in patient tumors. Analysis of two independent single-cell RNA sequencing datasets revealed strong fibroblast-associated expression of ADAMTS2 and ADAMTS14, whereas ADAMTS6, ADAMTS7, ADAMTS13, and ADAMTS16 were expressed across broader cellular compartments. An independent bulk fibroblast dataset also showed increased expression of ADAMTS2, ADAMTS6, ADAMTS7, and ADAMTS13 in CAFs compared with normal prostate fibroblasts. These findings are particularly relevant given the established association between reactive stroma and prostate cancer progression. Ayala and colleagues demonstrated that histological features of reactive stroma were associated with biochemical recurrence [43]. More recently, Ding and colleagues reported associations between stromal collagen content, cellularity, biochemical recurrence, and prostate cancer-specific mortality [44]. The association of several ADAMTS members with adverse clinical outcomes may partly reflect changes in stromal abundance and fibroblast activation during disease progression.

ADAMTS2 and ADAMTS7 showed distinct expression patterns across CAF subpopulations. ADAMTS2 was preferentially enriched in myCAFs, which are characterized by contractile and matrix-producing transcriptional programs, whereas ADAMTS7 showed relatively greater expression in iCAFs within the pan-cancer CAF atlas. The distinction between these fibroblast states was previously described by Öhlund and colleagues in pancreatic cancer [11]. Although both ADAMTS2 and ADAMTS7 were associated with ECM-related genes in our prostate cancer datasets, the relationship between ADAMTS7 and collagen gene expression was less consistent across cohorts. ADAMTS2, by comparison, showed a reproducible association with collagen-expressing stromal populations. This difference points to distinct biological contexts for ADAMTS2 and ADAMTS7 expression within the tumor stroma and highlights the potential relevance of individual ADAMTS members to CAF heterogeneity.

The strong association between ADAMTS2 and collagen gene expression is consistent with its established biochemical function. ADAMTS2, ADAMTS3, and ADAMTS14 belong to a subgroup of procollagen N-proteinases responsible for the extracellular processing of fibrillar procollagens, a critical step in collagen fibril formation [21, 22]. In our analysis, genes co-expressed with ADAMTS2 were enriched for ECM organization and collagen fibril organization. At the single-cell level, most ADAMTS2-positive stromal cells also expressed COL1A1, COL1A2, COL3A1, and COL4A2. This relationship was particularly strong in myCAFs. Analysis of The Cancer Genome Atlas prostate adenocarcinoma cohort (TCGA-PRAD) further revealed strong positive correlations between ADAMTS2 and individual collagen genes. The coordinated expression of ADAMTS2 and these genes may reflect the increased demand for procollagen processing in matrix-producing fibroblasts. Its preferential enrichment in myCAFs places ADAMTS2 within a stromal transcriptional program associated with collagen synthesis and organization.

ADAMTS2 and ADAMTS7 also shared seven ECM-associated genes: COL12A1, COL18A1, COL4A1, COL4A2, MMP2, MMP14, and PXDN. COL4A1 and COL4A2 occupied central positions in the protein interaction network, highlighting the association of these ADAMTS members with basement membrane components [14]. The presence of MMP2, MMP14, and PXDN further links their expression to matrix turnover and organization [45, 46]. Some of these genes are also expressed by vascular-associated stromal populations, indicating that the shared ECM signature extends beyond fibroblasts. The biological significance of ADAMTS2 in the stroma may not be limited to its role in procollagen processing. Carter and colleagues demonstrated opposing roles for ADAMTS2 and ADAMTS14 in myofibroblast differentiation and function in pancreatic cancer models, involving changes in TGFβ availability [47]. Their findings raise the possibility that ADAMTS2 participates in both matrix remodeling and the regulation of fibroblast phenotypes.

The relationship between ADAMTS2 expression and Gleason grade was another important finding of this study. ADAMTS2 expression was strongly correlated with the composite collagen gene score (ρ = 0.93), and both increased with Gleason grade. This pattern indicates that the ADAMTS2-associated collagen transcriptional program is more prominent in high-grade prostate tumors. Increased fibroblast abundance, changes in CAF composition, and transcriptional activation within existing stromal populations could each contribute to this relationship. An important consideration is that the collagen score was constructed from genes already associated with ADAMTS2. The score is therefore partly circular. Its strong correlation with ADAMTS2 reflects, in part, the gene selection strategy and should not be interpreted as independent validation. Nevertheless, the parallel increase in ADAMTS2 expression and collagen gene expression with Gleason grade links this stromal transcriptional program to histologically aggressive prostate cancer.

To investigate the transcriptional regulation of ADAMTS2, we examined potential upstream signaling pathways and transcription factors associated with its expression. TGFβ signaling was the most enriched candidate upstream pathway associated with ADAMTS2 co-expressed genes. RUNX1, SMAD2, and SMAD3 were preferentially expressed in myCAFs and showed increased co-expression in ADAMTS2-positive stromal cells. Previous work by Halperin and colleagues linked RUNX1 upregulation to transcriptional and epigenetic changes in breast cancer-associated fibroblasts [48]. Kapusta and colleagues also reported altered transcription factor activity during CAF formation in prostate cancer models [49]. In our analysis, public chromatin immunoprecipitation sequencing (ChIP-seq) datasets revealed RUNX1 and SMAD2/SMAD3 occupancy near the ADAMTS2 transcription start site, with predicted binding motifs overlapping these regions. These observations raise the possibility that TGFβ-associated RUNX1/SMAD signaling coordinates ADAMTS2 expression with collagen-related transcriptional programs in myCAFs. However, the relevance of the available ChIP-seq data to prostate CAFs requires verification. Whether RUNX1 and SMAD proteins directly regulate ADAMTS2 transcription, independently or cooperatively, requires experimental validation.

This study has several limitations. Our analyses were based on publicly available transcriptomic datasets and therefore establish associations rather than causal relationships. Increased ADAMTS transcript abundance does not necessarily reflect increased protein expression or proteolytic activity, just as increased collagen gene expression does not directly demonstrate collagen deposition [50]. Survival associations may be influenced by clinical variables and stromal content, and multivariable analyses are needed to determine the independent prognostic significance of individual ADAMTS members. Differences in cohort composition, sampling sites, and tissue representation may also influence comparisons between prostate adenocarcinoma and NEPC. In single-cell datasets, transcript dropout and differences in cell recovery can affect estimates of ADAMTS-expressing populations [51, 52]. CAF classifications derived from a pan-cancer atlas may not fully represent the diversity of prostate-specific fibroblast states. Protein-level validation and functional studies in prostate-derived fibroblasts will be necessary to establish whether ADAMTS2 actively contributes to CAF activation and ECM remodeling.

In conclusion, our study identifies distinct clinical associations and cellular expression patterns among ADAMTS family members in prostate cancer. ADAMTS2 emerged as a candidate marker of collagen-associated myCAFs, with its associated transcriptional program becoming more prominent in high-grade tumors. These findings highlight the stromal context of ADAMTS2 expression and identify TGFβ-associated RUNX1/SMAD signaling as a potential regulatory mechanism. Future studies should determine the contribution of ADAMTS2 to collagen processing and matrix organization and establish the transcriptional mechanisms governing its expression in prostate CAFs.

## Materials and Methods

### a. ADAMTS family expression and clinicopathological analysis

RNA sequencing (RNA-seq) data and clinical annotations from The Cancer Genome Atlas Prostate Adenocarcinoma (TCGA-PRAD) cohort were obtained through UCSC Xena (https://xenabrowser.net/) [27]. For tumor-normal comparisons, expression was analyzed as log₂(TPM + 1). Ensembl identifiers were mapped to gene symbols using org.Hs.eg.db. Where multiple identifiers mapped to the same symbol, the identifier with the highest mean expression across samples was retained. Primary tumors (n = 501) and normal prostate tissues (n = 52) were identified using TCGA sample barcodes. Differences in expression were assessed using the Wilcoxon rank-sum test with Benjamini-Hochberg (BH) correction across genes.

For Gleason score analysis, normalized HiSeqV2 expression data and clinical annotations were obtained from UCSC Xena. Tumors were classified as GS6, GS7, GS8 or GS9-10, with normal prostate tissues as the reference group. Expression differences were assessed using the Kruskal-Wallis test followed by pairwise Wilcoxon rank-sum tests against normal tissues. Spearman’s rank correlation was used to assess expression trends across increasing Gleason scores.

Expression data from the Human Prostate Single-cell Atlas (HuPSA/ProAtlas) were analyzed across nonmalignant prostate, adenocarcinoma (GS6-GS9 combined), and neuroendocrine prostate cancer (NEPCa) [28]. KRT7 and progenitor-like groups were excluded. Expression was analyzed as log₂(TPM + 1), and group differences were assessed using the Kruskal-Wallis test followed by pairwise Wilcoxon rank-sum tests.

### **b.** Survival analysis

Associations between ADAMTS expression and progression-free survival were evaluated using Kaplan-Meier Plotter (https://kmplot.com/analysis/) [29]. Patients were stratified into high- and low-expression groups for each gene. Hazard ratios, 95% confidence intervals and log-rank P-values were retrieved for all 19 ADAMTS family members. P-values were adjusted across genes using the BH method.

### **c.** Gene expression analysis in prostate cell lines

Expression data were obtained from the Cancer Dependency Map (DepMap; https://depmap.org/portal/, release 26Q1) [30] and combined transcriptome dataset of human prostate cancer cell lines (CTPC) [31]. DepMap expression was analyzed as log₂(TPM + 1) for BPH1, LNCaP, C4-2B, 22Rv1, VCaP, PC3, NCI-H660 and LASCPC. CTPC expression was analyzed in fragments per kilobase of transcript per million mapped reads (FPKM). Cell lines were classified as androgen receptor (AR)-positive adenocarcinoma, AR-negative adenocarcinoma or NEPCa. Pairwise Wilcoxon rank-sum tests were performed with BH correction across genes and group comparisons.

### **d.** Single-cell RNA sequencing data processing and cell-type annotation

Single-cell RNA sequencing (scRNA-seq) datasets GSE137829 and GSE181294 were obtained from the Gene Expression Omnibus (GEO; https://www.ncbi.nlm.nih.gov/geo/) [32] and analyzed independently using Seurat[33]. Only prostate-derived samples were included. For GSE181294, a maximum of 3,000 cells per sample was randomly selected. Cells with ≤200 or ≥7,000 detected genes or ≥20% mitochondrial transcript content were excluded. Expression data were log-normalized, and the 2,000 most variable genes were selected for principal component analysis (PCA). Sample-level batch correction was performed using Harmony where applicable [34]. Unsupervised clustering and uniform manifold approximation and projection (UMAP) used the first 30 dimensions, with a clustering resolution of 0.5. Cell populations were annotated using cluster-level expression scores of established lineage-specific markers.

Fibroblast and myofibroblast populations were subsetted and reclustered using the first 15 dimensions at a resolution of 0.8. Stromal populations were annotated as fibroblasts, smooth muscle cells, pericytes, inflammatory cancer-associated fibroblasts (iCAFs), myofibroblastic CAFs (myCAFs) or metabolic CAFs (meCAFs) based on marker gene signatures. ADAMTS expression was examined across major cell populations and stromal subtypes using normalized expression and the proportion of expressing cells. For GSE181294, stromal expression was additionally examined across healthy, adjacent normal and tumor tissues. ADAMTS expression across annotated fibroblast subpopulations was also examined using the PanCAF database.

### **e.** Differential gene expression analysis in prostate fibroblasts

Bulk RNA-seq datasets GSE85606 and GSE270705 were obtained from GEO. GSE85606 included three CAF and three normal prostate fibroblast samples; GSE270705 included three normal fibroblast and three CAF samples associated with the BPH1 model. For GSE85606, raw read counts were normalized using the median-of-ratios method in DESeq2 [35]. Differential expression was assessed using a negative binomial generalized linear model with fibroblast type as the explanatory variable. Log₂ fold changes and standard errors were estimated, with BH correction for multiple testing. Normalized counts were log₂-transformed after adding a pseudocount of 1 and averaged within groups. Gene-wise z-scores were calculated for relative expression profiling.

### **f.** Functional enrichment and protein association network analysis

Genes co-expressed with ADAMTS2 and ADAMTS7 were retrieved from the scCAF atlas (https://gist-fgl.github.io/sc-caf-atlas/). Gene Ontology biological process enrichment was performed separately for each gene set using enrichR and Enrichr (https://maayanlab.cloud/Enrichr/) [36, 37]. Genes associated with ECM organization were compared between the two profiles. Protein association networks were constructed using STRING (https://string-db.org/)[38].

### **g.** Single-cell gene co-expression analysis

Co-expression analyses were performed independently in GSE137829 and GSE181294 for ADAMTS2, ADAMTS7 and seven shared ECM-associated genes (COL12A1, COL18A1, MMP14, MMP2, PXDN, COL4A1 and COL4A2). Cells were classified as gene-positive or gene-negative using a normalized expression threshold greater than zero. For each gene pair, the proportion of cells expressing the partner gene was calculated separately in ADAMTS-positive and ADAMTS-negative populations. Enrichment was defined as the ratio of these proportions and expressed on a log₂ scale.

Analyses were conducted across all cells, stromal cells and individual stromal subtypes. Populations containing fewer than 10 ADAMTS-positive cells were excluded. Expression frequencies were compared using Fisher’s exact test with BH correction within each dataset and cellular compartment. Dual-gene expression patterns were mapped onto UMAP embeddings using four mutually exclusive categories: neither gene expressed, ADAMTS alone, partner gene alone or both genes expressed.

The same expression-based classification was used to examine candidate transcription factors in GSE137829 stromal cells. Bidirectional frequencies were calculated as the proportion of ADAMTS2-positive cells expressing each transcription factor and the proportion of transcription factor-positive cells expressing ADAMTS2. Expression of RUNX1, SMAD2 and SMAD3 across stromal subtypes was assessed using scaled mean expression and the proportion of expressing cells.

### **h.** Correlation analysis and collagen-associated expression score

Spearman’s rank correlations were calculated between ADAMTS2 and 16 collagen genes using log₂(TPM + 1) expression from 497 TCGA-PRAD primary tumors, retaining one sample per patient(n = 497). P-values were adjusted using the BH method, and 95% confidence intervals were estimated using Fisher’s z-transformation. Correlations were categorized as low (|ρ| < 0.4), moderate (0.4 ≤ |ρ| < 0.7) or high (|ρ| ≥ 0.7).

A data-derived collagen score was calculated by standardizing the expression of collagen genes positively correlated with ADAMTS2 (ρ ≥ 0.7) across tumors and averaging their z-scores for each sample. The association between ADAMTS2 and the collagen score was assessed using Spearman’s rank correlation. Differences in ADAMTS2 expression and collagen scores across Gleason score groups were evaluated using the Kruskal-Wallis test.

### **i.** Transcription factor identification and promoter-binding analysis

ChIP-seq datasets were queried using ChIP-Atlas (https://chip-atlas.org/) [39] for transcription factor occupancy within ±1 kb of the ADAMTS2 transcription start site (TSS; GRCh38, chr5:179,344,461-179,346,461), using a MACS2 peak-calling threshold of q < 1 × 10⁻⁵. General transcriptional machinery, chromatin architectural proteins, histone modifications and epitope-tagged targets were excluded. Transcription factors were ranked by the number of experiments containing at least one overlapping peak. Fibroblast-derived experiments were identified from cell-type annotations.

ChIP-seq signal and peak files for RUNX1 (SRX23677918 and SRX063913), SMAD2 (SRX5186323) and SMAD3 (SRX5757568) were obtained from ChIP-Atlas. Experiments were selected based on promoter peak fold enrichment. Signal tracks spanning ±2 kb of the TSS were processed using rtracklayer [40]. Position frequency matrices from JASPAR (https://jaspar.elixir.no/) [41] were converted to position weight matrices, and both DNA strands were scanned using Biostrings. Motif matches were classified as strong (≥0.90), moderate (0.85-<0.90) or weak (0.80-<0.85) based on relative scores. Predicted motif coordinates were intersected with factor-specific ChIP-seq peaks. Sequence logos were generated using ggseqlogo[42].

### **j.** Statistical analysis and visualization

Analyses were performed in R (https://www.r-project.org/). Statistical tests were two-sided, and P-values or BH-adjusted P-values <0.05 were considered significant, as appropriate. Data processing and visualization used data.table, AnnotationDbi, org.Hs.eg.db, ggplot2, Seurat, Harmony, DESeq2, enrichR, rtracklayer, Biostrings, pheatmap, ggvenn and ggseqlogo. Figures were exported at 600 dpi.

## Data availability

All datasets are publicly available. TCGA-PRAD data are available through UCSC Xena and the Genomic Data Commons (https://portal.gdc.cancer.gov/). GEO accessions are GSE137829, GSE181294, GSE85606 and GSE270705. ChIP-seq experiments are available through ChIP-Atlas and the Sequence Read Archive (https://www.ncbi.nlm.nih.gov/sra/) under the SRX accessions listed above.

## Ethical approval

Ethical approval was not required for this study as it did not involve human participants or animal subjects.

## Funding

No specific grant was received for this study.

## Author contributions

**Jannatul Fardous:** Conceptualization, Formal analysis, Investigation, and Data interpretation, Writing - original draft, and review & editing**. Md. Niaz Morshed:** Conceptualization, Formal analysis, Investigation, and Data interpretation, Writing - original draft, and review & editing. **Md Mahbub Hasan**: Supervision, Data interpretation, Writing - review & editing. **Omar E. Franco**: Project administration, Supervision, Writing - review & editing. Equal contribution: Jannatul Fardous and Md. Niaz Morshed

## Conflict of interest

The authors declare that they have no competing interests.

## Notes

### Competing Interest Statement

The authors have declared no competing interest.

