## Supplementary File for "Integrative transcriptomic profiling reveals ADAMTS2-associated collagen remodeling as a marker of myofibroblastic cancer-associated fibroblasts in aggressive prostate cancer"

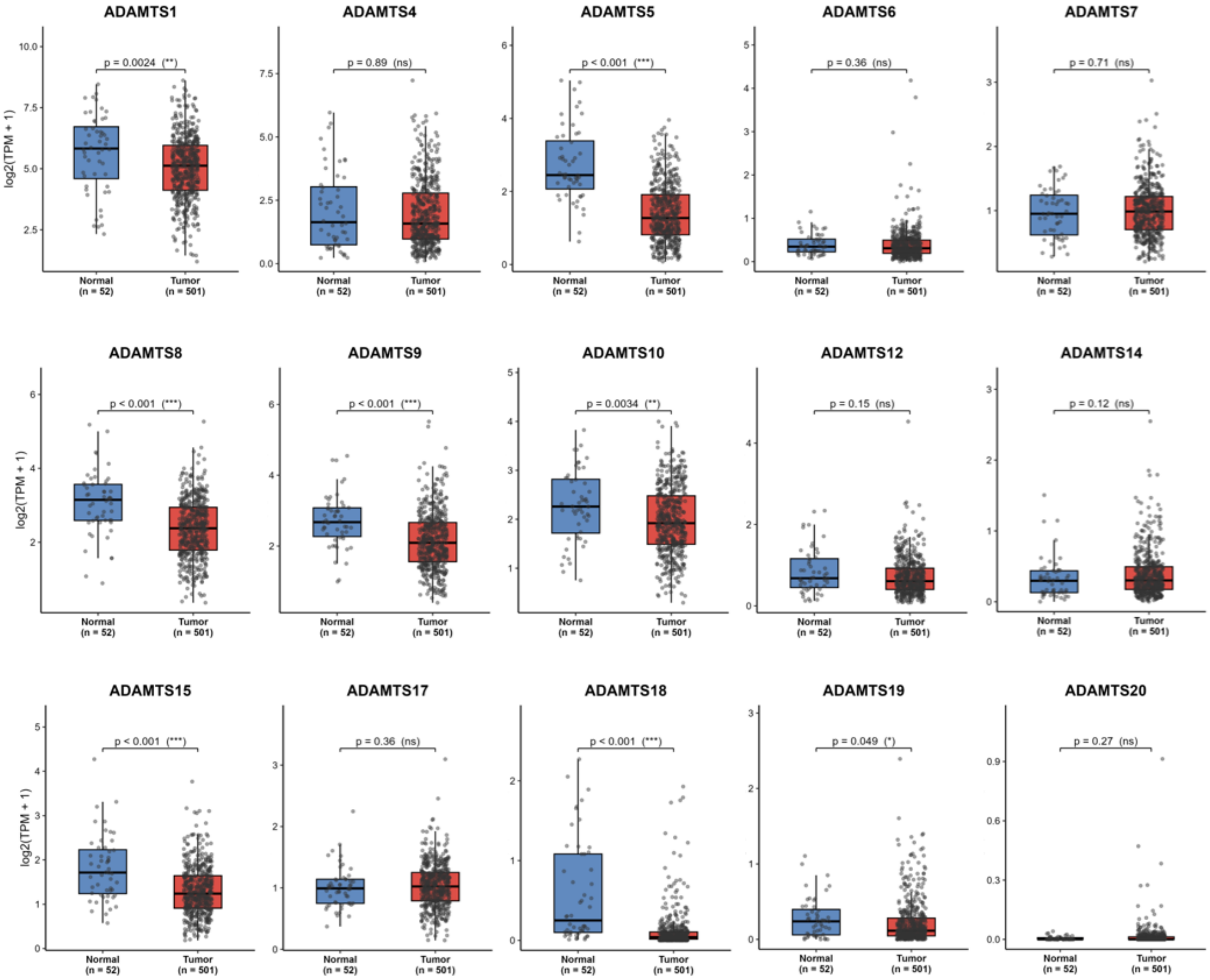


**Supplementary Figure S1. Expression profiles of additional ADAMTS family members in prostate cancer.** Boxplots showing the expression of 15 ADAMTS family members in normal prostate and prostate tumors from the TCGA-PRAD cohort. Statistical significance is indicated by the corresponding p-values; ns, not significant.

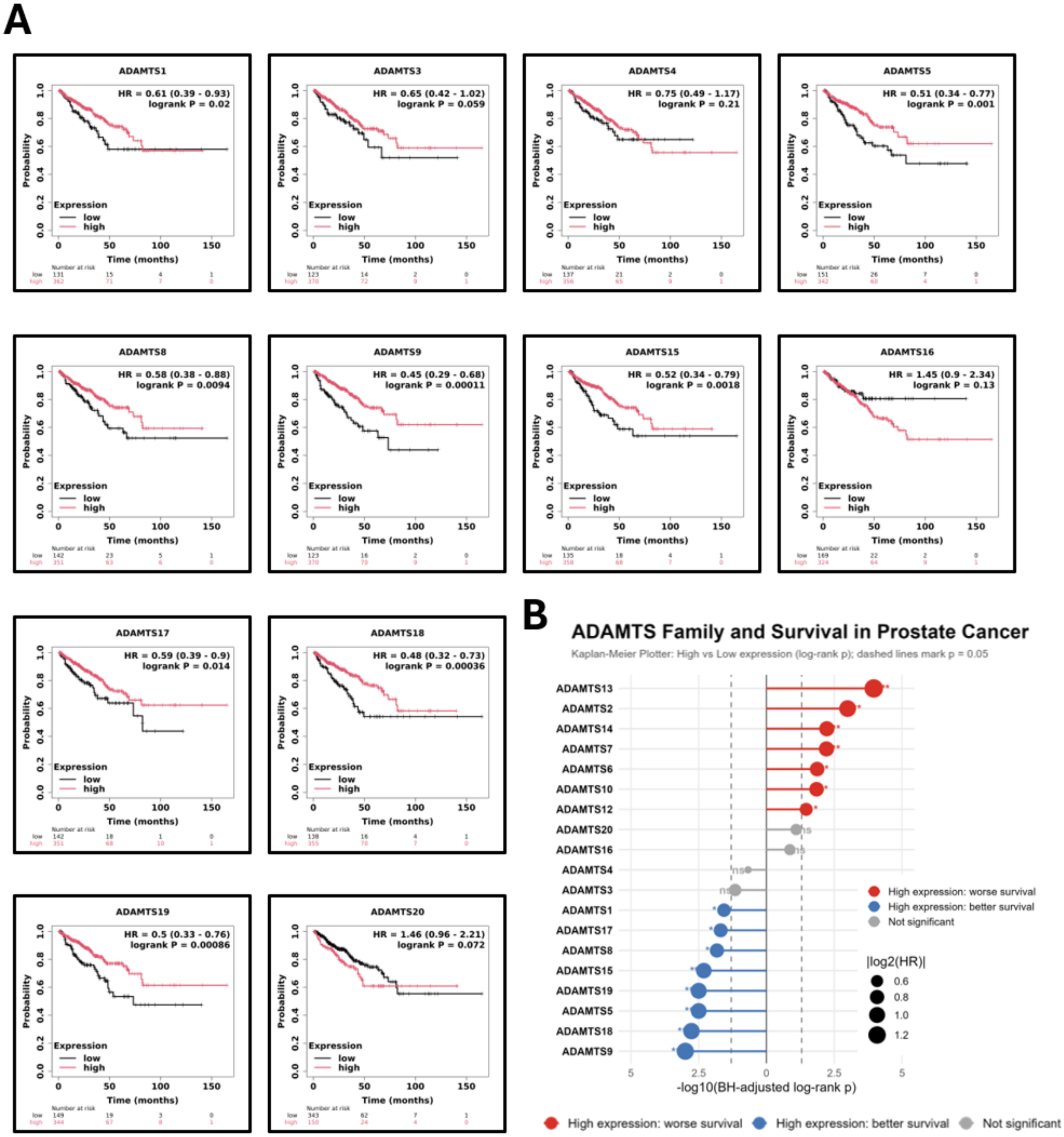



**Supplementary Figure S2. Association of ADAMTS family gene expression with progression-free survival in prostate cancer.** (A) Kaplan-Meier curves for additional ADAMTS family members in the TCGA-PRAD cohort, stratified by high (red) and low (black) gene expression. Hazard ratios (HRs), 95% confidence intervals, log-rank p-values, and numbers at risk are shown. (B) Lollipop plot summarizing survival associations across ADAMTS family members. Dashed lines indicate the adjusted significance threshold ($p = 0.05$).

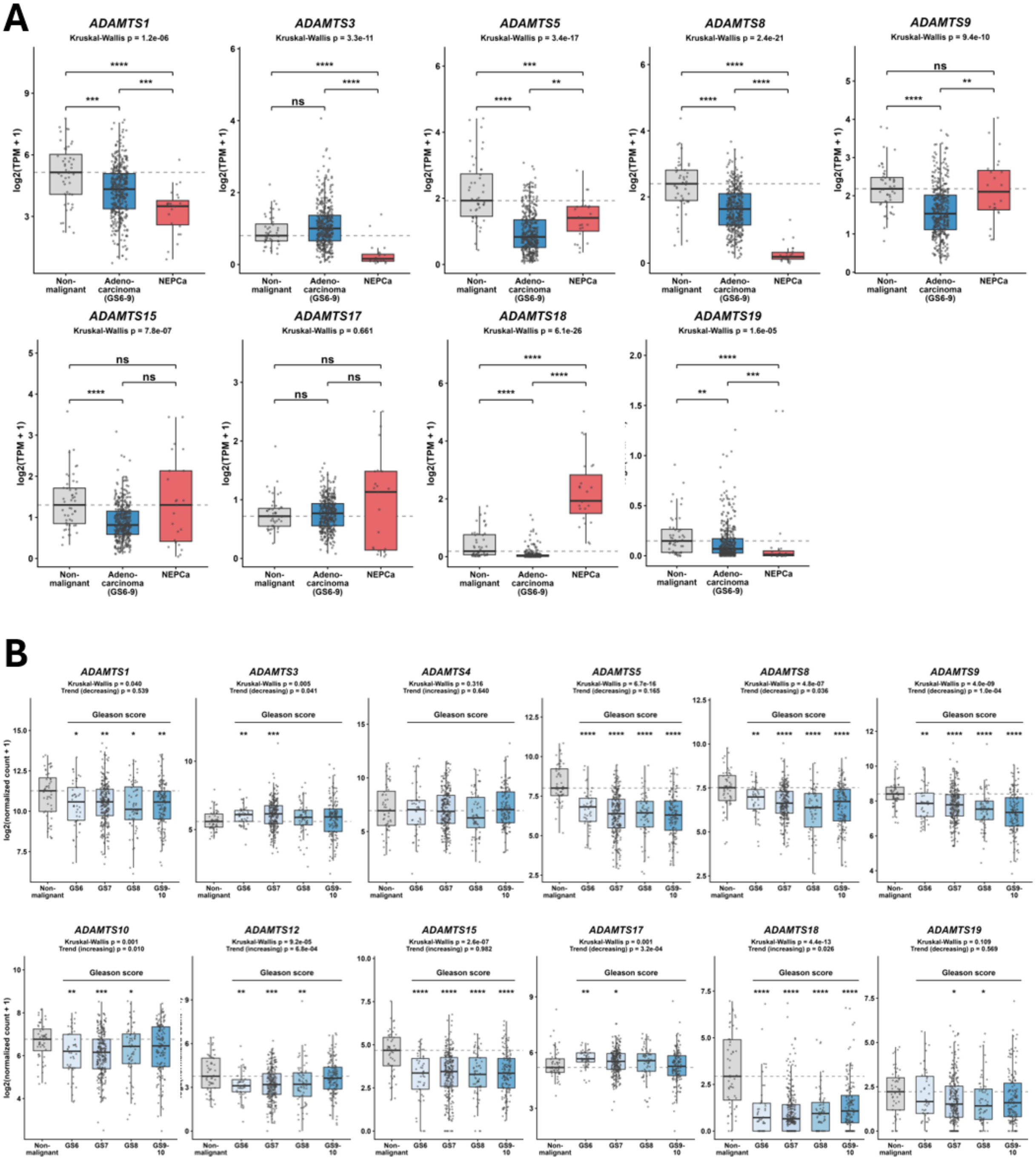


**Supplementary Figure S3. Expression patterns of additional ADAMTS family members across prostate cancer subtypes and Gleason scores.** (A) Expression of additional ADAMTS genes in non-malignant prostate tissues, prostate adenocarcinoma (GS6-9), and neuroendocrine prostate cancer. (B) Expression of additional ADAMTS genes across non-malignant prostate tissues and tumors stratified by Gleason score (GS6, GS7, GS8, and GS9-10). Group differences were assessed using the Kruskal-Wallis test, and expression trends across Gleason scores were evaluated in (B). Statistical significance: ns, not significant; *$p < 0.05$, **$p < 0.01$, ***$p < 0.001$, ****$p < 0.0001$.

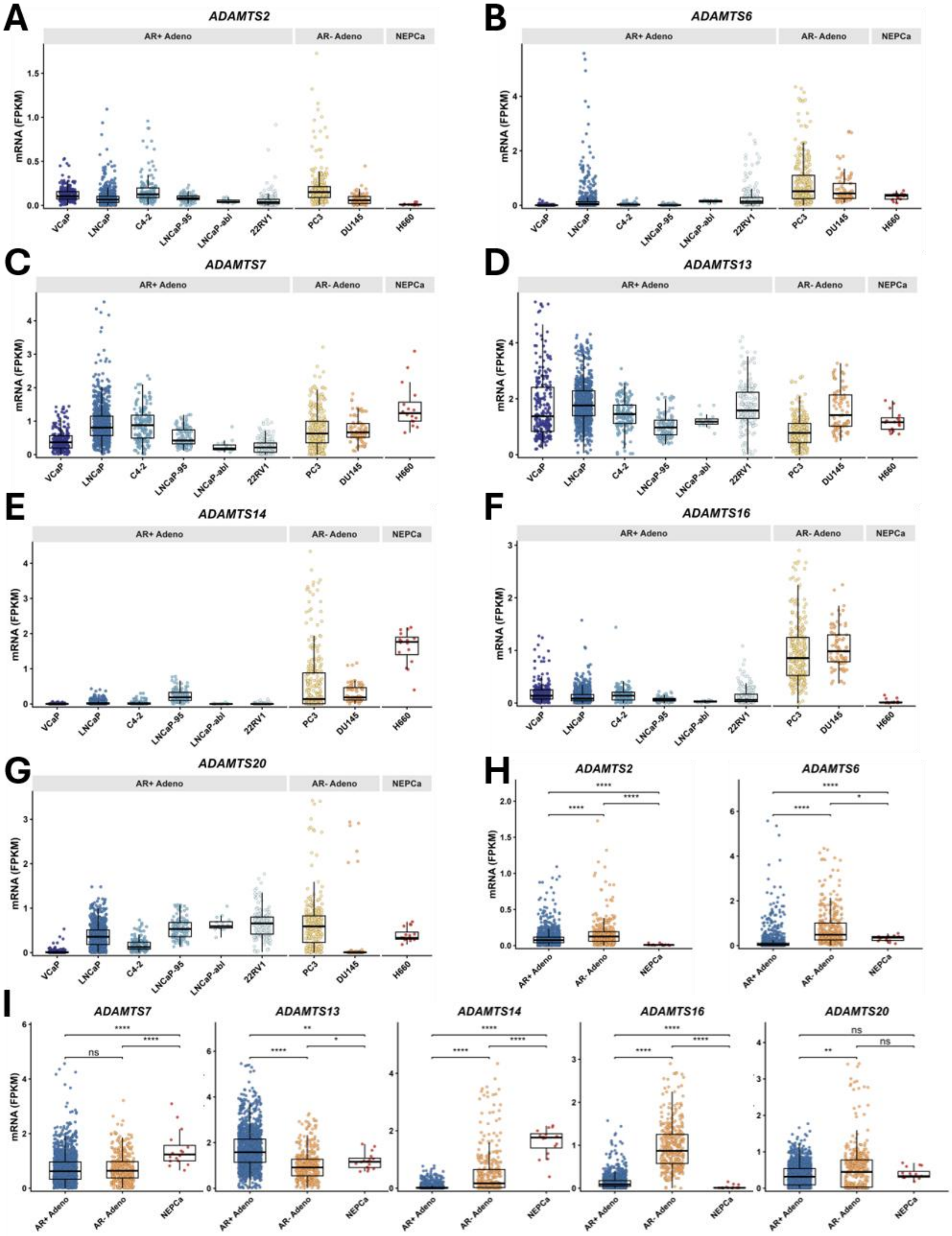


**Supplementary Figure S4. Expression profiles of selected ADAMTS family members across prostate cancer cell lines.** (A-G) Expression of ADAMTS2, ADAMTS6, ADAMTS7, ADAMTS13, ADAMTS14, ADAMTS16, and ADAMTS20 across individual prostate cancer cell lines. (H-I) Comparison of ADAMTS expression among androgen receptor-positive ($AR^+$) adenocarcinoma, androgen receptor-negative ($AR^-$) adenocarcinoma, and neuroendocrine prostate cancer cell line groups. Statistical significance: ns, not significant; *$p < 0.05$, **$p < 0.01$, ***$p < 0.001$, ****$p < 0.0001$.

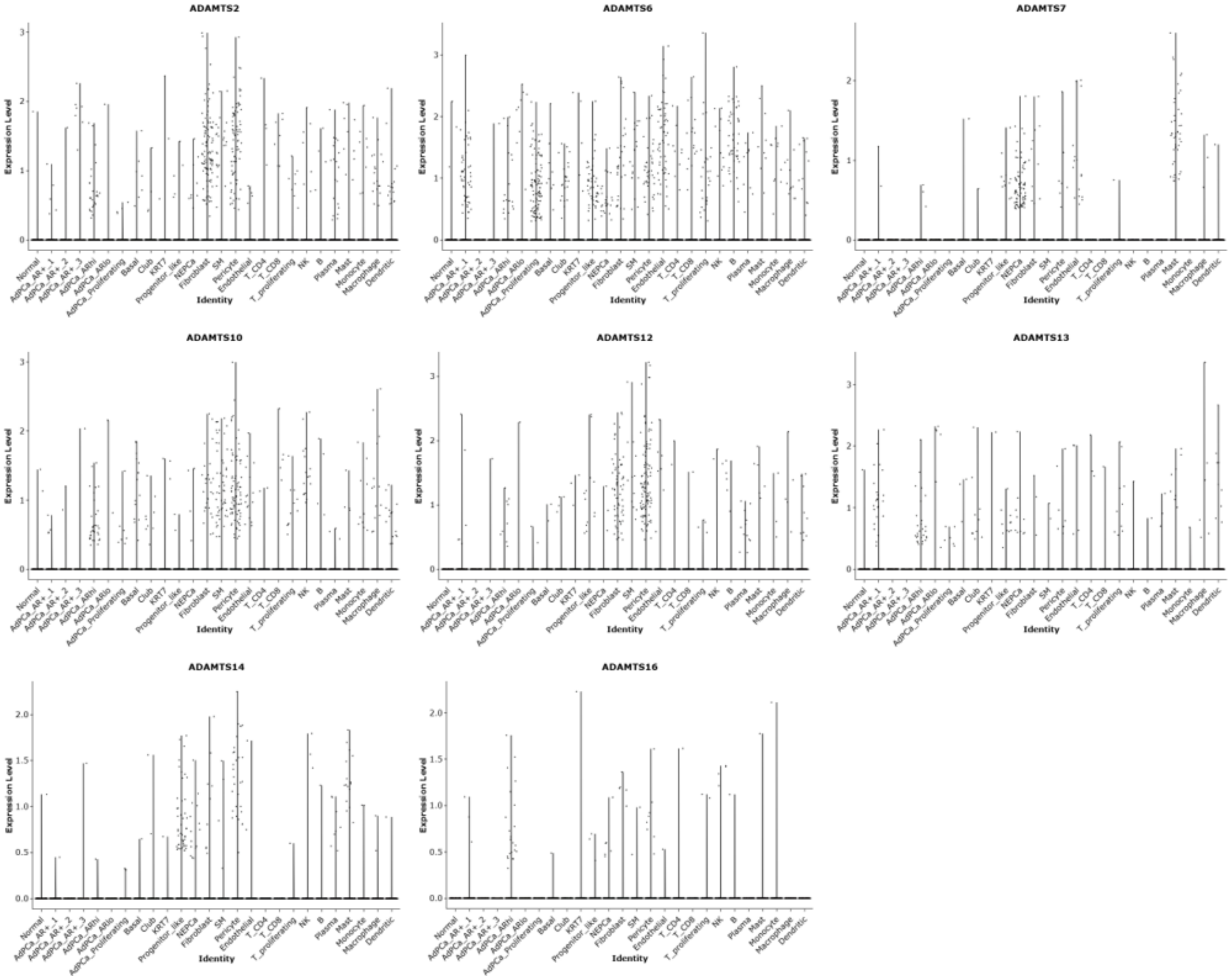


**Supplementary Figure S5. Single-cell expression profiles of selected ADAMTS family members.** Violin plots showing the expression of ADAMTS2, ADAMTS6, ADAMTS7, ADAMTS10, ADAMTS12, ADAMTS13, ADAMTS14, and ADAMTS16 across annotated epithelial, malignant, stromal, and immune cell populations in a prostate cancer scRNA-seq dataset analyzed from HuPSA and MoPSA database.

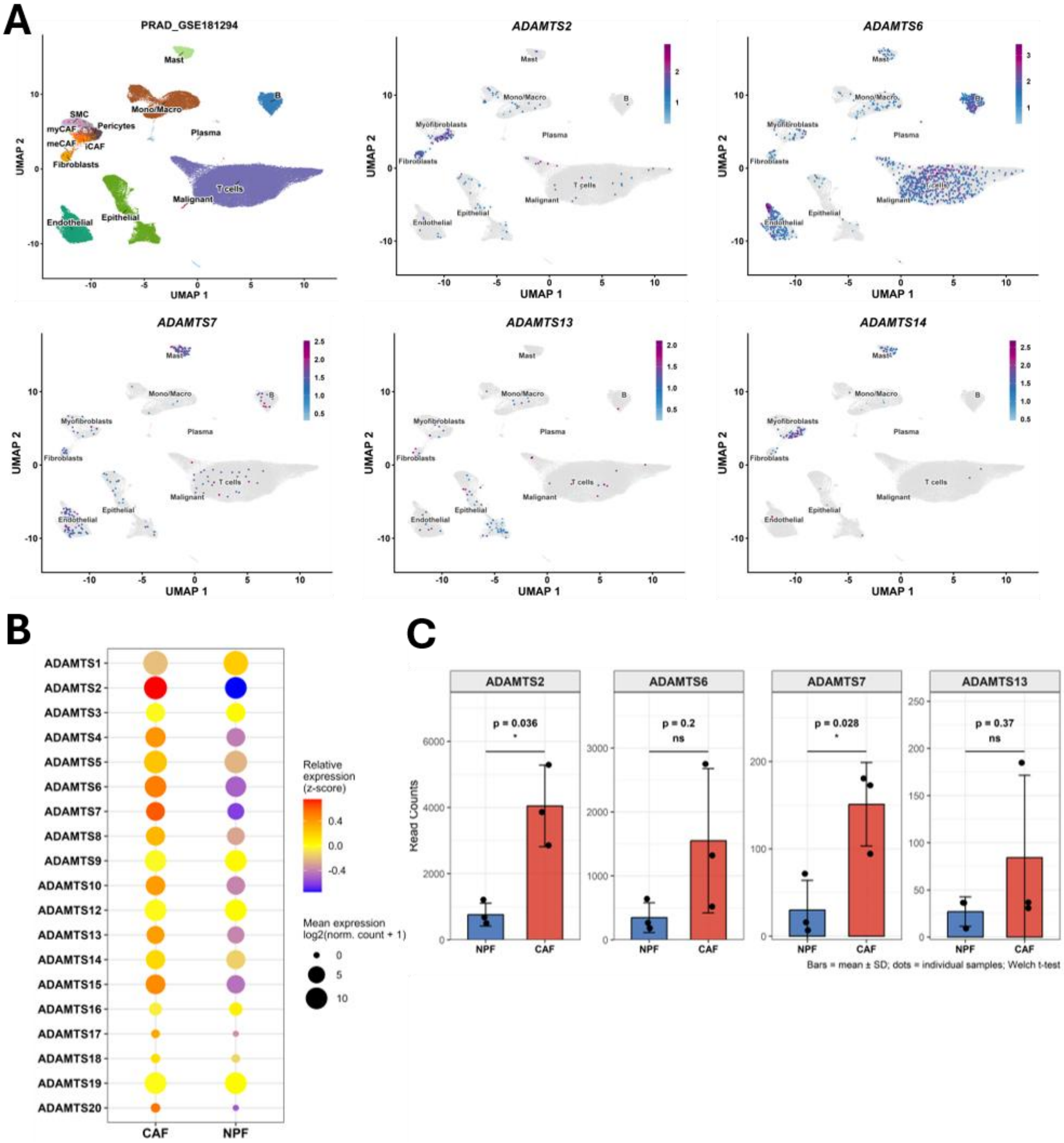


**Supplementary Figure S6. Independent single-cell and bulk transcriptomic analyses of ADAMTS expression in prostate CAF.** (A) UMAP plots showing annotated cell populations and the expression of ADAMTS2, ADAMTS6, ADAMTS7, ADAMTS13, and ADAMTS14 in the scRNA-seq dataset GSE181294. (B) Dot plot showing ADAMTS family gene expression in cancer-associated fibroblasts (CAFs) and normal prostate fibroblasts (NPFs). (C) Comparison of ADAMTS2, ADAMTS6, ADAMTS7, and ADAMTS13 read counts between CAFs and NPFs. Statistical significance was assessed using Welch’s t-test; ns, not significant.

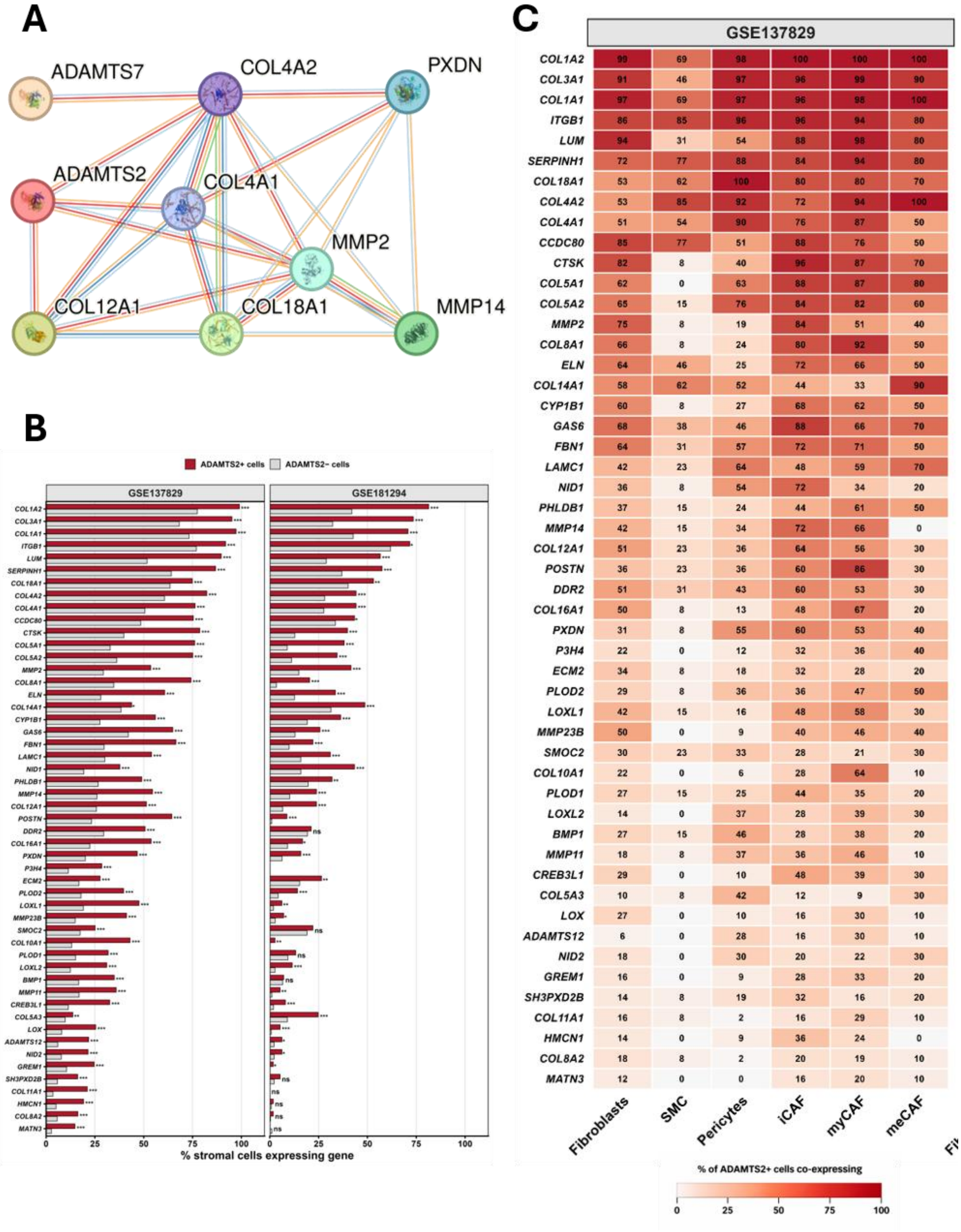


**Supplementary Figure S7. ADAMTS2-associated extracellular matrix organization in prostate cancer stromal cells.** (A) Protein-protein interaction (PPI) network showing known and predicted functional associations among ADAMTS2, ADAMTS7, and shared ECM-associated proteins. (B)

Comparison of ECM organization-associated gene expression frequencies between ADAMTS2-positive and ADAMTS2-negative stromal cells in GSE137829 and GSE181294. (C) Heatmap showing the percentage of ADAMTS2-positive cells co-expressing ECM-associated genes across stromal subpopulations in GSE137829. Statistical significance: ns, not significant; *$p < 0.05$, **$p < 0.01$, ***$p < 0.001$.

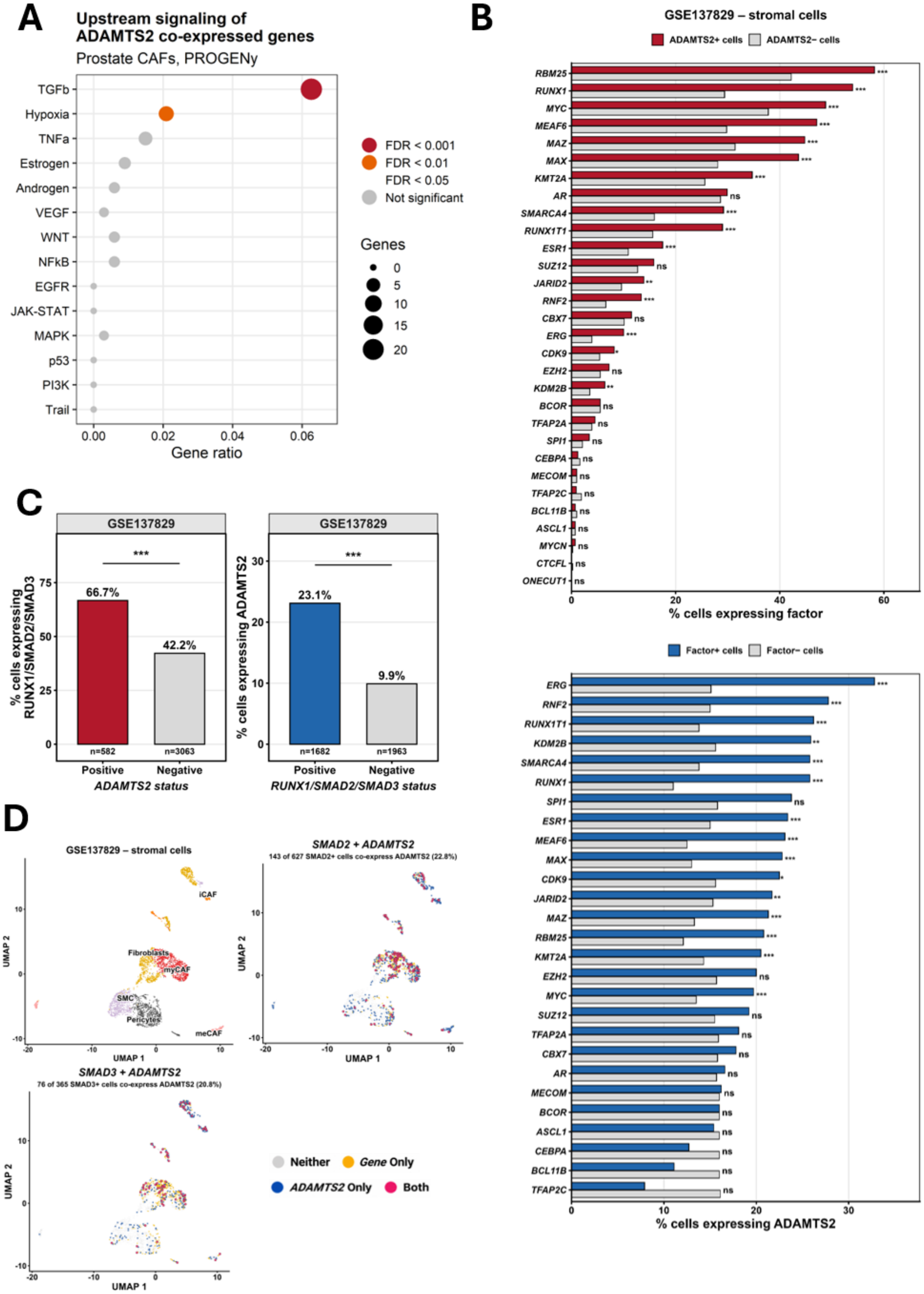



**Supplementary Figure S8. Upstream signaling pathways and candidate transcriptional regulators associated with ADAMTS2 expression in prostate tumor stromal cells.** (A) PROGENy pathway enrichment analysis of genes co-expressed with ADAMTS2 in prostate CAFs. (B) Bidirectional co-expression analysis of ADAMTS2 and candidate transcriptional regulators in stromal cells from GSE137829. (C) Comparison of expression frequencies between ADAMTS2-positive and -negative cells and between RUNX1/SMAD2/SMAD3 module-positive and -negative cells. (D) UMAP plots showing annotated stromal populations and the co-expression of ADAMTS2 with SMAD2 and SMAD3. Statistical significance: ns, not significant; *$p < 0.05$, **$p < 0.01$, ***$p < 0.001$.
